# Masculinizing Hormone Therapy Induces Cardiac and Arterial Fibrosis in Association with *Slit3* Overexpression in mice

**DOI:** 10.64898/2026.11.30.770396

**Authors:** Virginie Grouthier, Sarah Guimbal, Pierre Mora, Philippe Alzieu, Antonin Lamaziere, Coralie Fontaine, Candice Chapouly, Thierry Couffinhal, Marie-Ange Renault

## Abstract

**Background:** Masculinizing gender-affirming hormone therapy (mGAHT) is associated with increased cardiovascular risk in transgender men. Notably transgender men display cardiac hypertrophy and arterial stiffness. However, the underlying cellular and molecular mechanisms are unknown.

**Methods:** We developed a female-to-male (FtM) mouse model consisting of 12-month-old ovariectomized C57BL/6J female mice treated with testosterone enanthate for 9 weeks. Cardiac structure and function were assessed by echocardiography and invasive catheterization. Cardiac and aortic fibrosis were quantified by histological analysis. Fibrosis-related gene expression was measured by RT-qPCR in heart and aortic tissue, and in cultured cardiac fibroblasts and aortic smooth muscle cells (SMCs) stimulated with testosterone.

**Results:** FtM mice recapitulated key cardiovascular features of mGAHT, including cardiac hypertrophy and arterial stiffness. Cardiac hypertrophy was associated with significant interstitial fibrosis and upregulation of *Col1a1*, *Col3a1*, *Col8a1*, and *Timp1/4* mRNA, without overt cardiac dysfunction. Notably, cardiac hypertrophy was not driven by cardiomyocyte enlargement. In the aorta, mGAHT increased medial collagen deposition and collagen-to-elastin ratio, along with *Col1a1*, *Col3a1*, and *Lox* upregulation, consistent with vascular stiffening. *In vitro*, testosterone directly activated cardiac fibroblasts to upregulate *Col1a1* and *Timp1/2*. Aortic SMCs displayed a hybrid contractile–synthetic phenotype characterized by an upregulation of synthetic markers including *Spp1*, *Id2* and *Col1a1* and contractile markers including *Acta2 and Tagln1* mRNA under testosterone. In both cardiac fibroblasts and aortic SMCs, collagen upregulation was consistently associated with *Slit3* overexpression.

**Conclusion:** mGAHT promotes cardiac and vascular fibrosis through testosterone-driven *Col1a1* upregulation in cardiac fibroblasts and aortic SMCs, in which Slit3 may play a central role. These findings provide a mechanistic basis for the increased cardiovascular risk in transgender men and identify Slit3 as a potential therapeutic target.

## Introduction

Transgender people are people whose gender identity and/or gender expression differs from what is typically associated with the sex they were assigned at birth. Transgender male or transman refers to individuals who were assigned female at birth, but identify as male. Transgender woman or transwoman refers to individuals who were assigned male at birth, but identify as female ^1^.

It is difficult to estimate the proportion of the population that identifies as transgender ^2^. Epidemiological studies are far more prevalent in countries where access to healthcare is easier. Medical data are their primary source. However, these data are incomplete because not all transgender individuals undergo medical transition, which limits the ability to assess the prevalence of transgender population ^3^. Although exact figures are difficult to obtain, it is well established that the transgender population is increasing worldwide, with individuals seeking care at progressively younger ages. It is also worth noting that the ratio of transwomen to transmen has changed over the past few decades, tending to even out and, more recently, even reverse particularly among young people ^4^. Gender transition of transmen involves gender-affirming hormone therapy (GAHT) and, potentially, gender-affirming surgeries ^1^. Masculinizing GAHT (mGAHT) involves administering exogenous testosterone to achieve plasma concentrations comparable to those of cisgender men, which are 10 to 15 times higher than levels observed prior to treatment initiation. The aim of mGAHT is to masculinize the body of the person seeking to transition and thereby alleviate gender dysphoria. When administered under medical supervision, mGAHT is safe and beneficial to mental health ^5^. However, potential long-term risks are poorly known, so careful monitoring and screening are required to minimize adverse event. Indeed, epidemiological studies have reported increased cardiovascular mortality in transgender individuals, notably in transmen ^6,7^. More specifically, a cohort study based on Swedish national registries reported that the incidence of cardiovascular disease increases among transmen people after six years of GAHT ^8^. This finding was confirmed by a Danish study which showed that transmen have a higher incidence rate of cardiovascular disease than both cisgender women and cisgender men ^9^. In 2024, a meta-analysis revealed that transgender individuals faced a 40% higher risk of cardiovascular disease than their cisgender counterparts assigned the same sex at birth ^10^.

However, there are still limited data available on the effect of testosterone on the cardiovascular system in transmen. Nevertheless, recent studies suggest that mGAHT may increase blood pressure and heart rate, induce arterial stiffness and promote cardiac hypertrophy and fibrosis ^11^. Indeed, a cohort of 223 transmen with an average age of 26.1 years all treated with mGAHT, was followed for 4.5 years, during which the systolic blood pressure increased significantly within 2 to 4 months after mGAHT initiation (+2.63 mmHg; 95% CI [0.28–4.99], p=0.02)^12^. A Brazilian case-control cross-sectional study showed that after several years of mGAHT, pulse wave velocity (illustrating vascular stiffness) was significantly higher in transmen (7.4 ± 0.9 m/s, range 5.8–8.9 m/s) than in cisgender men (6.6 ± 1.0 m/s, range 3.8–9.0 m/s, p < 0.01) and cisgender women (6.9 ± 0.9 m/s, range 4.8–9.1 m/s, p = 0.02)^13^. Consistently, pulse wave velocity was found to be increased in a transmale mouse model (adult females treated with dihydrotestosterone) compared to the female control group (4.8 ± 1.0 m/s and 1.9 ± 0.3 m/s, respectively; p < 0.0001)^14^. Moreover, testosterone was shown to increase protein synthesis in female rat cardiomyocytes which suggests a direct hypertrophic effect in these cells ^15^. Consistently, a prospective cardiac MRI cohort study has recently demonstrated that transgender men display a significant increase in myocardial mass over 6 month treatment with mGAHT. Despite this structural changes, cardiac function including ejection fraction and cardiac output, remained unchanged ^16^.

In summary, mGAHT may induce arterial stiffness and hypertension, as well as cardiac hypertrophy; however, the underlying mechanisms are not known. In the present study, we developed a transmale mouse model in order to further investigate the mechanisms underlying the cardiovascular effects of mGAHT.

## Methods

### Mice

C57BL/6J were obtained from Charles River laboratories and bred in our animal facility. The experiments were performed in accordance with the guidelines from Directive 2010/63/EU of the European Parliament on the protection of animals used for scientific purposes and approved by the local Animal Care and Use Committee of Bordeaux University in Bordeaux, France. Only females were used. Animals were housed in a conventional facility, on a 12 h/12 h (light/dark) cycle, with water and food provided ad libitum. Mice were either euthanized by cervical dislocation or exsanguination under deep anesthesia (ketamine 100 mg/kg and xylazine 20 mg/kg, IP). To minimize pain caused by the exsanguination mice were subcutaneously administered 0.1 mg/kg buprenorphine 30 min before surgery.

### Establishment of the Female-to-Male (FtM) mouse model

Bilateral ovariectomy was performed 12-month-old C57BL/6J female mice under anaesthesia with isoflurane (3 vol% isoflurane). To minimize pain during surgery, mice received subcutaneous buprenorphine (0.1 mg/kg) 30 min before surgery. Bilateral ovariectomy was performed via a lower midline abdominal incision. The ovaries were exteriorized, the oviducts were ligated and cauterized, and the ovaries were excised. The abdominal wall and skin were closed in layers using non-absorbable sutures. To minimize post-surgery pain; Mice received daily subcutaneous meloxicam (20 mg/kg) injections for 3 days.

Starting 2 weeks later, mice were treated with testosterone (Figure S1A), following the protocol described by Kinnear ^17^. Mice received subcutaneous injections of 0.45 mg testosterone enanthate twice weekly for 9 weeks. Control mice consisted of female C57BL/6J mice receiving castor oil vehicle. We confirmed that testosterone and dihydrotestosterone levels were significantly higher in the FtM mice than in the female control group (Figure S1B-C). These levels were similar to those reported by Kinnear *et al*.

### Echocardiography

Left ventricle dimension were measured on a high-resolution echocardiographic system equipped with a 30-MHz mechanical transducer (VEVO 2100; VisualSonics, Inc) as described previously ^18,19^. Mice were anesthetized using isoflurane (3 vol% isoflurane). Mice were anchored to a warming platform in a supine position, limbs were taped to the echocardiograph electrodes, and chests were shaved and cleaned with a chemical hair remover to minimize ultrasound attenuation. UNI’GEL ECG (Asept Inmed), from which all air bubbles had been expelled, was applied to the thorax to optimize the visibility of the cardiac chambers. Ejection fraction was evaluated by planimetry as recommended ^20^. Two-dimensional, parasternal long-axis, and short-axis views were acquired, and the endocardial area of each frame was calculated by tracing the endocardial limits in the long-axis view, then the minimal and maximal areas were used to determine the LV end-systolic and end-diastolic volumes, respectively. The system software uses a formula based on a cylinder-hemiellipsoid model (volume=8×area2/3π/length). The LVEF was derived from the following formula: (end-diastolic volume−end-systolic volume)/end-diastolic volume×100.

### LV Pressure/Carotid blood Pressure Measurement

LV diastolic pressure measurement was assessed via invasive catheterization technique. Briefly, mice were anesthetized with isoflurane (3 vol% isoflurane). A Scisense pressure catheter (Transonic) was inserted into the LV through the common carotid artery. Pressure in the carotid and in the left ventricule was recorded using the LabChart software. End-diastolic pressure and heart rate were automatically calculated by a curve fit through end-systolic and end-diastolic points on the pressure plot.

### Blood sampling for biochemical marker analysis

Blood samples were collected by intracardiac puncture at the time of sacrifice. Plasma was separated by a 10-min centrifugation at 2500 g and then stored at −80 °C.

Blood collected into EDTA-coated tubes under terminal isoflurane anesthesia (3 vol% isoflurane) was analyzed for complete blood count, including red blood cell count, white blood cell count and differential, hemoglobin concentration, hematocrit, and platelet count, was performed using an automated counter (scil Vet abc Plus+).

### Histology

Before harvest, heart was perfused with 8 g/L KCl containing NaCl 0.9% to stop the heart in diastole. The heart and the aorta were fixed in methanol for 24 to 72 h. Tissues were paraffin-embedded after two 30-minute incubations in Xylene and two 30-minute incubations in paraffin. Seven µm thick sections were then done using a microtome.

Cardiomyocyte mean surface area was measured using the ImageJ software after membrane staining with WGA (wheat germ agglutinin), Alexa Fluor 488 conjugate (Invitrogen). Cardiac fibrosis was assessed after Sirius red staining of heart sections by quantifying the percentage of red stained area. Aortic fibrosis was assessed after Masson’s trichrome staining of aortic cross-sections by quantifying the percentage of green-stained area. Elastin content was assessed after Weigert’s elastin stain on aortic cross-sections by quantifying the percentage of purple-stained area. Capillary leakage was measured after fibrinogen (FGB) staining of heart sections and quantified as the mean FGB-positive areas. Leukocyte infiltration in the heart was quantified using anti-CD45 antibodies and quantified as the number of CD45+ cells/mm². Cardiac capillary density was determined by immunofluorescence staining using an anti-podocalyxin antibody and quantified as the number of capillaries per mm² of tissue section.

Quantifications done on images were acquired using Axiozoom V16 or Axioscope A1 (Zeiss) under ×200 magnification. They were conducted on 6 randomly selected images for the heart and one cross-sectional image for the aorta, and performed using the ImageJ/Fiji v2.0.0-rc-59 software (National Institutes of Health) by an investigator blinded to group. More precisely, each sample received a unique number. At the end of the experiment, the genotype/treatment for each sample was unveiled to enable data analysis.

Representative confocal images were taken with a ZEISS LSM 700 scanning confocal microscope (Carl Zeiss, Germany).

### Immunostaining procedure

After dewaxing tissue sections, they were rinsed with phosphate-buffered saline (PBS), and incubated for 20 min in 3% H_2_O_2_ containing PBS for 20 min at room temperature to inhibit endogenous peroxidase. Next, blocking was done by incubating slides for 30 min in PBS containing 10% donkey serum at room temperature. Slides were then incubated with primary antibodies (see Table S1 for primary antibody references) diluted in PBS containing 5% donkey serum and 0.1% Tween 20 for 2 h at 37 °C. After washing the slides 3 times for 5 min with PBS, they were incubated with the secondary antibodies diluted in PBS containing 5% donkey serum and 0.1% Tween 20 for 1 h at room temperature (see Table S2 for secondary antibody references). At the end, slides were rinsed 3 times for 5 min with PBS.

For immunohistochemical analyses, a 3rd step was carried out. e.i. tissues sections were incubated with streptavidin-conjugated Horse radish peroxidase (Amersham) diluted (1/100) in PBS containing 5% donkey serum and 0.1% Tween 20 for 30 min at room temperature. Staining was then revealed with a 3,3′-Diaminobenzidine (DAB) substrate kit (Vector Laboratories) and tissue sections were counterstained with hematoxylin before they were mounted with Eukitt.

For immunofluorescent staining, slides were incubated for 30 min in a 70% ethanol bath containing 1 mg/mL of Sudan Black to mask tissue auto-fluorescence. Sections were mounted between slide and coverslip in a mounting medium containing 4’,6-diamidino-2-phenylindole (DAPI) (Fluoromount-G™, with DAPI, Invitrogen) to label the nuclei.

### Quantitative RT-PCR

RNA was isolated using Tri Reagent® as instructed by the manufacturer (Molecular Research Center Inc), from tissue that had been snap-frozen in liquid nitrogen and homogenized. For quantitative RT-PCR analyses, total RNA was reverse transcribed with M-MLV reverse transcriptase (Promega). Amplification was performed on an AriaMx Real-Time PCR system (Agilent Technologies) using GoTaq® qPCR Master Mix (Promega). After a 3-minute hot start at 95 °C, amplification was done by 40 cycles in which denaturation was done at 95 °C for 30 s, annealing at 60 °C for 15 s, and extension at 72 °C for 20 s. Primer sequences are reported in Table S3. The relative expression of each mRNA was calculated by the comparative threshold cycle method and normalized to 18S rRNA mRNA expression.

### Western blots

Hearts were homogenized in RIPA lysis buffer supplemented with protease and phosphatase inhibitor cocktails. Proteins were separated by SDS-PAGE and transferred onto nitrocellulose membranes. After blocking, membranes were incubated overnight at 4°C with the following primary antibodies (see Table S1 for primary antibody references). Alexa-Fluor-conjugated secondary antibodies were incubated for 1 hour at room temperature (See Table S2 for secondary antibodies references). Band intensities were quantified by densitometry using ImageJ software, and phosphorylation levels were normalized to total protein expression for each target (phospho-AKT/AKT and phospho-4EBP1/4EBP1 ratios).

### Smooth Muscle Cell Culture

Rat aortic smooth muscle cells (R-ASM-580; Lonza) were cultured in DMEM/F12 medium supplemented with 20% fetal bovine serum. Cells from passages 3 to 10 were used. Cells were starved in 0.5% containing fetal bovine serum, phenol red-free medium for 16 hours before testosterone treatment

### Isolation and Culture of Mouse Cardiac Fibroblasts

Mouse fibroblasts were isolated from 10-day-old pups. Briefly, hearts were dissociated using 2 mg/mL type IV collagenase (Gibco™, ThermoFisher) for 1 hour at 37°C and the resulting dissociated cells were filtered on a 30 µm strainer and centrifuged. Cells were cultured in DMEM containing 4.5g/L glucose and 10% fetal bovine serum. Cells at passage 1 were used. Cells were starved in 0.5% containing fetal bovine serum, phenol red-free medium for 16 hours before testosterone treatment.

### In situ hybridization

Prior to harvest, heart was perfused with 8 g/L containing NaCl 0.9% to stop the heart in diastole, it was then fixed with 10% formaline, paraffin-embedded and cut into 5 μm thick sections.

Slit3 mRNA was labeled using the RNAscope™ Probe-Mm-Slit3 (cat# 542771) (Bio-Techne) respectively. Probes were identified using RNAscope multiplex fluorescent reagent kit V2 and RNA-Protein Co-Detection Ancillary Kit (Advanced Cell Diagnostics) following the manufacturer‘s instructions.

### Statistics

Results are reported as mean±SEM. Comparisons between groups were analyzed for significance with the nonparametric Mann-Whitney U test or the Kruskal-Wallis test followed by Dunn multiple comparison test (for >2 groups) using GraphPad Prism v8.0.2 (GraphPad, Inc, San Diego, CA). The normality and variance were not tested. Differences between groups were considered significant when p ≤ 0.05.

## Results

With the aim to investigate the cardiovascular effects of mGAHT, we developed a transmale mouse model consisting of 12-month-old ovariectomized female mice administered with 0.45 mg of testosterone, 2 times per week for 9 weeks. These mice are named FtM (female-to-male) mice in the entire manuscript. Aged matched female mice administered with castor oil (vehicle) instead of testosterone were used as control.

FtM mice displayed significantly higher levels of testosterone (FtM 5.92±1.13 ng/mL vs Control 0.16±0.05 ng/mL, p=1.14×10^−4^) and DHT (FtM 0.26±0.03 ng/mL vs Control 0.01±0.01 ng/mL, p=4.00×10^−4^) than control female mice. Body weight did not differ between the FtM and control groups but, adipose tissue mass was significantly reduced in FtM mice (Figure S1D-E). This suggests an increased lean body mass, as would be expected upon testosterone exposure. Surprisingly, no differences in haematocrit or haemoglobin levels were observed between the MtF group and the female control group (Figure S1F-G).

### M-GAHT induced cardiac hypertrophy, and arterial stiffness in female mice

At first, we verified our FtM mouse model recapitulated the main cardiovascular effects of mGAHT reported in the literature so far, i.e. arterial stiffness, cardiac hypertrophy and increased heart rate. As expected, we found that FtM mice showed significantly increased heart weight over tibia length ratio associated with increased cardiac wall (left ventricular posterior wall and interventricular septum) thickness, altogether signing cardiac hypertrophy (Figure 1A-C). Notably, mGHAT-induced cardiac hypertrophy was not associated with cardiac dysfunction in our model. Even through ejection fraction was slightly diminished in FtM mice in comparison to control mice, the difference remained insignificant (Figure 1D). FtM mice did not displayed diastolic dysfunction attested by unchanged left-ventricule end-diastolic pressure (Figure 1E). *Nppa* and *Nppb* mRNA expression in the ventricles were unchanged either (Figure 1F-G). Finally, the stoke volume was not affected by mGAHT (Figure 1H). However, FtM mice had increased heart rate, suggesting increased cardiac output (Figure 1I).

**Figure 1:**
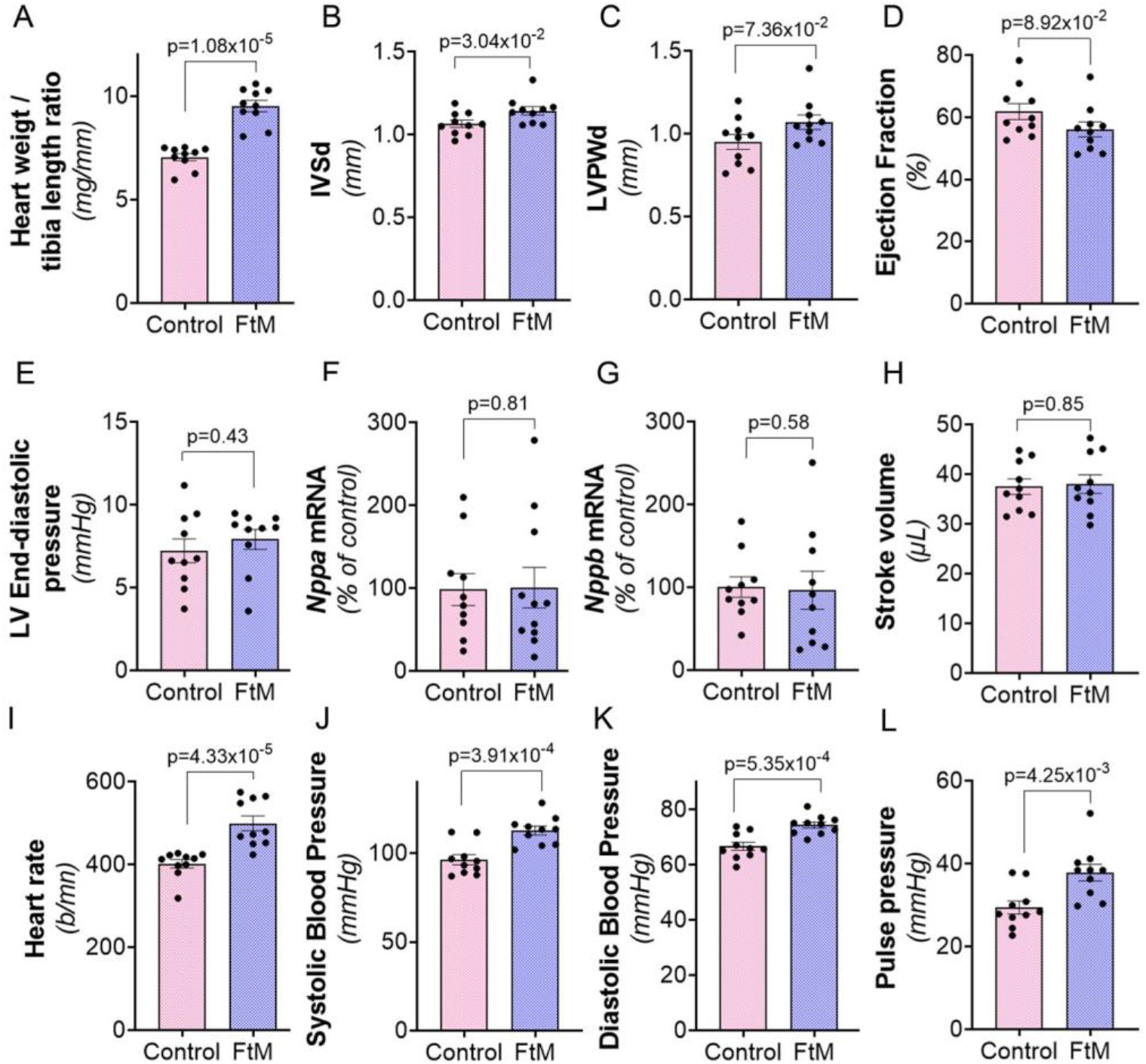
Cardiac hypertrophy and arterial stiffness are induced by mGAHT in Female-to-male (FtM) mice. C57BL/6 female mice underwent bilateral ovariectomy at 12 months of age. Two weeks later, they received 0.45 mg of testosterone enantate injection 3 times a week for 9 weeks. Aged matched sham operated mice were used as control. (A) Heart hypertrophy was assessed by calculating the heart weight over tibia length ratio. (B) Diastolic interventricular septum (IVSd) thickness and (C) diastolic left ventricular (LV) posterior wall (LVPwd) thickness were calculated via echocardiography. (D) LV ejection fraction was assessed via echocardiography. (E) LV end-diastolic pressure (LV EDP) was measured by LV catheterization. (F) Nppa and (G) Nppb, gene expression associated with cardiac hypertrophy were quantified by RT-qPCR in total heart extracts and normalized to 18S rRNA. (H) Stroke volume was calculated by subtracting diastolic from systolic ejection volume (µl). (I) Heart rate, (J) systolic, (K) diastolic, and (L) systolic-diastolic blood were measured via left ventricular catheterization. Data were analyzed using the Mann-Whitney *U* test. n=10mice/group. FtM: female-to-male mice.

The expected increase in arterial stiffness was investigated by measuring systolic and diastolic carotid blood pressure. FtM mice displayed both elevated systolic and diastolic arterial blood pressure which is consistent with previous investigations ^21^. Moreover, FtM mice exhibited a significantly greater systolic-diastolic difference, which is indicative of an increased vascular stiffness (Figure 1J-L).

Overall, our model confirms the previously reported potential cardiovascular effects of mGAHT. Notably, this first set of data highlight that the combination of ovariectomy and administration of supraphysiological levels of testosterone in female mice induce a higher heart rate, cardiac hypertrophy and arterial stiffness.

### mGAHT-induced cardiac hypertrophy is associated with cardiac fibrosis

With the aim to investigate mechanisms underlying mGAHT-induced cardiac hypertrophy, we first measured cardiomyocyte size after WGA staining of heart sections. Interestingly, no significant increase in cardiomyocyte size was detected in the hearts of FtM mice when compared the one of female controls (Figure 2A-B). Accordingly, we found no evidence of changes in the phosphorylation of AKT and 4EBP1, two signalling molecules involved in protein synthesis and known to play a key role in adaptive, physiological cardiac hypertrophy (Figure S2A-C). Then, we measured the expression of genes involved in cardiomyocyte remodelling and differentiation, including *Mef2c*, *Myh6, Myh7*. *Mef2c* and *Myh6* mRNAs level were similar in FtM and control heart, however, *Myh7* mRNA was significantly diminished in the heart of FtM mice (Figure S2D-F). This is pretty unexpected considering elevated Myh7 mRNA levels but not diminished Myh7 mRNA levels are typically associated with cardiac hypertrophy ^22^. However, this could be consistent with the previously reported effect of testosterone ^23^. To verify this possible effect of testosterone, we isolated cardiomyocytes from adult female mice, showed that treatment with 10⁻⁷ M testosterone reproduced this decrease in Myh7 expression (Figure S2G).

**Figure 2:**
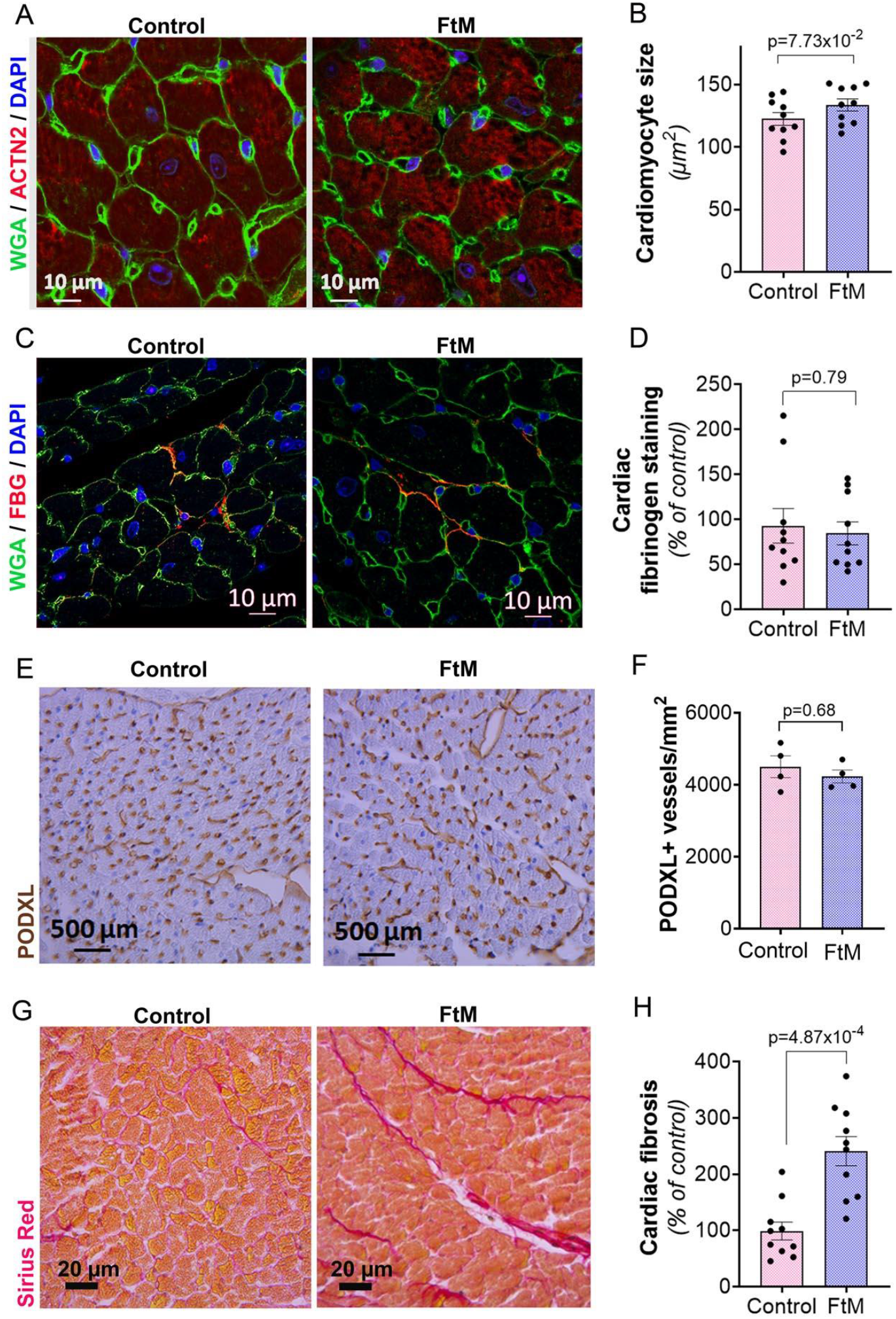
Cardiac hypertrophy observed in FtM mice is associated with cardiac fibrosis. (A) Heart cross sections were costained with fluorescein isothiocyanate–labeled WGA (wheat germ agglutinin) and anti-ACTN2 (actinin alpha 2) antibodies. Scale bars: 10 µm. (B) Cardiomyocyte cross-sectional area was measured using ImageJ software. (n=10 mice/group). (C) Heart cross-sections were costained with WGA and anti-FGB (fibrinogen beta chain) antibodies. Scale bars: 10 µm. (D) FGB extravasation was quantified using the ImageJ software. (n=10 mice/group). (E) Heart cross-sections were immunostained with anti–podocalyxin like (PODXL) antibodies to identify endothelial cells. Scale bars: 20 µm. (F) The number of PODXL+ capillaries per mm2 was counted using the ImageJ software. (n=4 mice/group). Heart cross-sections were stained with Sirius red to identify fibrosis (Scale bars: 20 µm) and (F) cardiac fibrosis was quantified using Image J software. (n=10 mice/group). Data were analyzed using the Mann-Whitney *U* test. FtM: female-to-male mice.

Next, to further investigate mechanisms that could be responsible for cardiac hypertrophy, we assessed myocardial oedema, capillary density, and fibrosis. No difference in fibrinogen extravasation was observed in heart sections from FtM mice compared with those of female controls, suggesting the absence of significant capillary leakage and subsequent cardiac oedema (Figure 2C-D). Cardiac capillary density was found to be similar between FtM and control mice (Figure 2E-F). In contrast, Sirius red staining of cardiac sections revealed a significant increase in interstitial collagen deposit in the hearts of FtM mice compared with female controls (Figure 2G-H) demonstrating that mGAHT may promote cardiac fibrosis. The pro-fibrotic effect of mGAHT was confirmed by measuring mRNA level of several genes encoding collagen chains. Notably, we found *Col1a1*, *Col3a1* and *Col8a1* mRNA levels were significantly elevated in the hearts of FtM mice in comparison to control female mice (Figure 3A-C). Additionally, we found that the expression levels of several mRNA encoding metallopeptidase inhibitors were increased in FtM hearts, this was the case of *Timp1* and *Timp4*, but not *Timp2* (Figure 3D-F).

**Figure 3:**
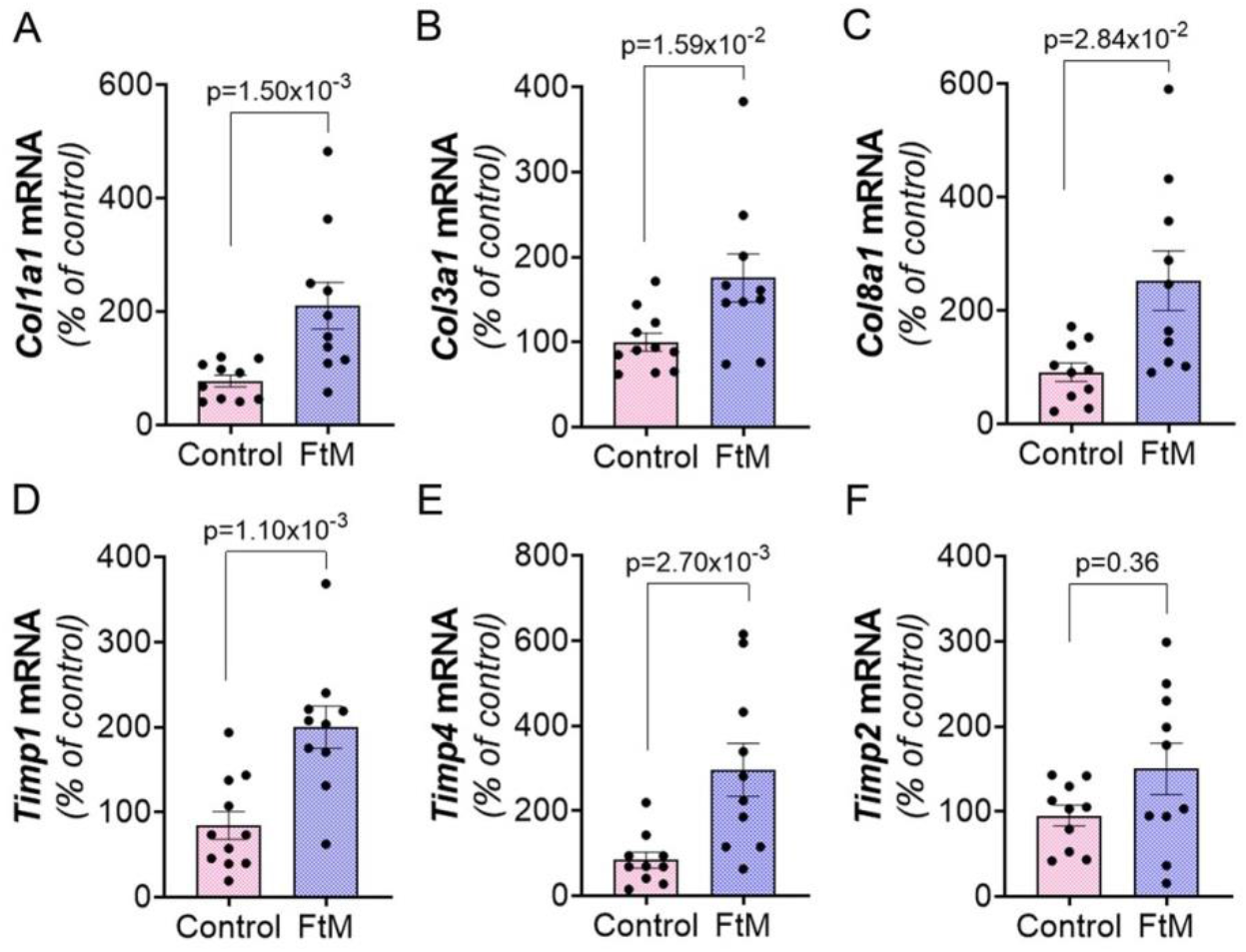
Cardiac fibrosis- and extracellular matrix-related genes are upregulated in the hearts of FtM mice compared with controls. Gene expression associated with cardiac fibrosis and extracellular matrice (*Col1a1* (A), *Col3a1* (B), *Col8a1* (C), *Timp1* (D), *Timp2* (E), *Timp4* (F) mRNA) were quantified by RT-qPCR in total heart extracts and normalized to *18S* rRNA. Data were analyzed using the Mann-Whitney *U* test. n=10mice/group. FtM: female-to-male mice.

Altogether these results demonstrate that mGAHT-induced cardiac hypertrophy is associated with significantly increased cardiac interstitial fibrosis. This was associated with a significantly higher number of vimentin-positive cardiac fibroblasts density in the hearts of FtM mice compared to female control mice (Figure S2H-I).

### Testosterone directly signals to cardiac fibroblasts to promote pro-fibrotic genes expression

We then sought to decipher mechanism causing the increase in matrix deposition. Since inflammatory cells are known to play a role in the development and progression of cardiac fibrosis by activating fibroblasts ^24^, we then tested whether mGAHT would promote a pro-inflammatory phenotype in female mice. First, we counted blood leukocytes and found no relevant variation in the total leukocyte, lymphocyte and granulocyte counts between the 2 groups of mice (Figure S3A-C). In addition, we assessed CD45+ cell infiltration in the heart and found that CD45+ leukocyte density was equivalent in FtM mice and control female mice, suggesting fibroblast activation is not due to cardiac inflammation (Figure S3D-E).

In order to determine whether mGAHT, especially testosterone directly affects cardiac fibroblasts, we isolated cardiac fibroblasts from female mice and treated them with testosterone. We verified that these cells express Vimentin (VIM) but not platelet endothelial cell adhesion molecule 1 (PECAM1), or CD45 (Figure S4A-B). Also, we confirmed they express the main sex hormone receptors i.e. androgen receptor (*Ar*) and estrogen receptor (*Esr1*). Interestingly, *Ar* and *Esr1* gene expression was strongly upregulated by testosterone (Figure S4D-E). Consistent with our *in vivo* results, testosterone did induce a significant increase in *Col1a1* mRNA expression in cultured fibroblasts (Figure 4A). On the other hand, it did not modulate *Col3a1* or *Col8a1* mRNA *levels* (Figure 4B-C). We also observed significant increases in the expression of *Timp1* and *Timp2*, but not *Timp4* (Figure 4D-F).

**Figure 4:**
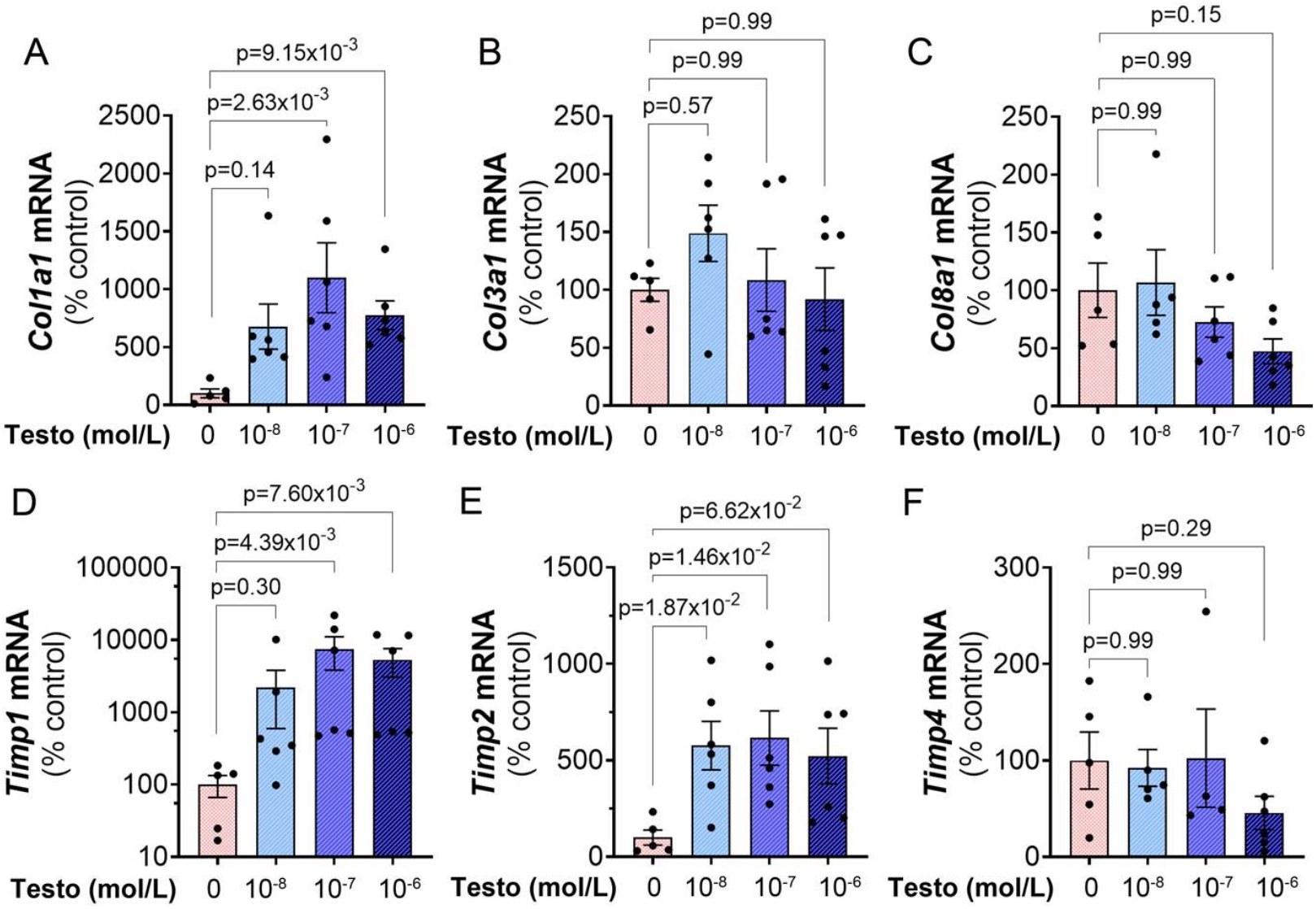
Cardiac fibroblasts promote pro-fibrotic genes expression with testosterone treatment. Cardiac fibroblasts of female mice were treated or not with testosterone (10^−6^, 10^−7^ 10^−8^ nmol/L) for 6 hours. Gene expression associated with cardiac fibrosis and extracellular matrice (Col1a1 (AF Col3a1 (B), Col8a1 (C), Timp1 (D), Timp2 (E), Timp4 (L) mRNA) were quantified by RT-qPCR in total heart extracts and normalized to 18S rRNA. Data were analyzed using the Mann-Whitney *U* test. (n=4 or 6 independent cell culture wells per condition.)

These last set of data demonstrate testosterone promotes cardiac fibrosis at least in part by modifying the phenotype of cardiac fibroblasts.

### Testosterone increases *Col1a1* and *Col3a1* mRNA expression, which correlates with an upregulation of *Slit3* mRNA

Since Slit3 was recently shown to participate in fibroblast activation in the setting of cardiac overloard ^25^, and suggested to be a transcriptional target of testosterone ^26^, we tested whether testosterone-induced collagen chain encoding gene upregulation was associated with *Slit3* upregulation. Interestingly, *Slit3* gene expression was significantly increased in the hearts of FtM mice compared with control females (Figure 5A). At the same time, cultured cardiac fibroblasts showed a significant increase in *Slit3* expression following treatment with testosterone (Figure 5B). We also verified that the Slit3 receptors were indeed expressed in fibroblasts (*Robo1* mRNA expression cycle threshold (Ct) value: 24.38 ± 0.31, *Robo2* mRNA expression Ct value: 29.02 ± 0.59 and *Robo4* mRNA expression Ct value: 29.03 ± 0.43).

**Figure 5:**
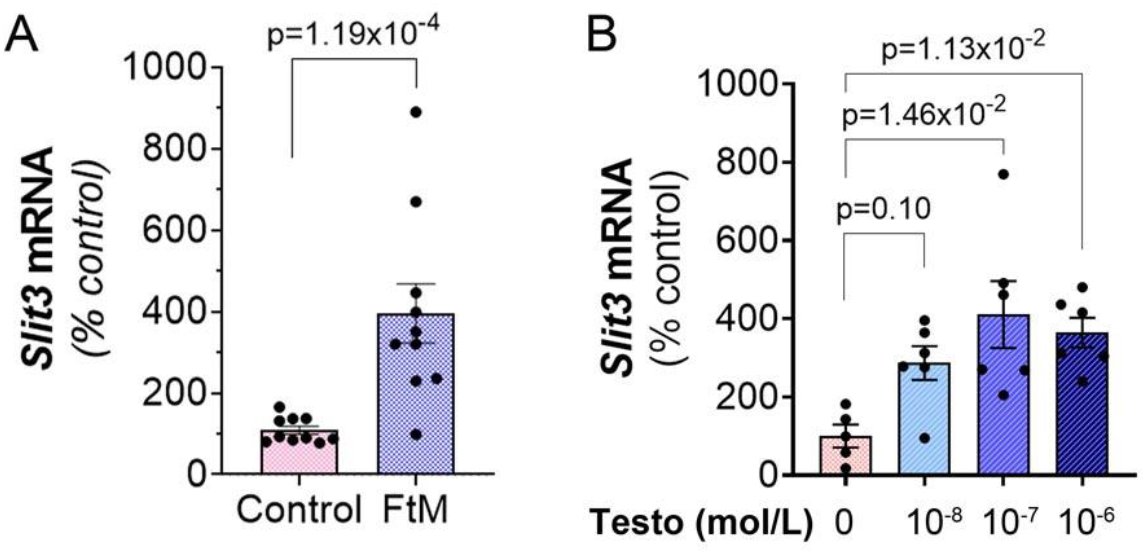
Testosterone increases Slit3 mRNA expression in heart of FtM mice and in cardiac fibroblasts treated with testosterone in vitro. *Slit3* mRNA were quantified by RT-qPCR in total heart extracts (A) (n=10mice/groups) and in cardiac fibroblast in vitro (B) (n=5 or 6 independent cell culture wells per condition.) and normalized to *18S* rRNA. Data were analyzed using the Mann-Whitney *U* test.

### mGAHT increases medial collagen content

Given the increased vascular stiffness observed in FtM mice, we hypothesized mGAHT may also increase collagen deposition in artery walls. To test this hypothesis, we performed Masson trichrome staining of aorta cross sections. Similarly to what we observed in the heart, we found that the collagen content of the aorta media was significantly higher in FtM mice than in control mice (Figure 6A-B). Elastin levels, on the other hand, did not change significantly, (Figure 6C-D). Overall, the collagen-to-elastin ratio increased markedly in the aortic walls of the FtM mice (Figure 6E), which is consistent with increased vascular stiffness.

**Figure 6:**
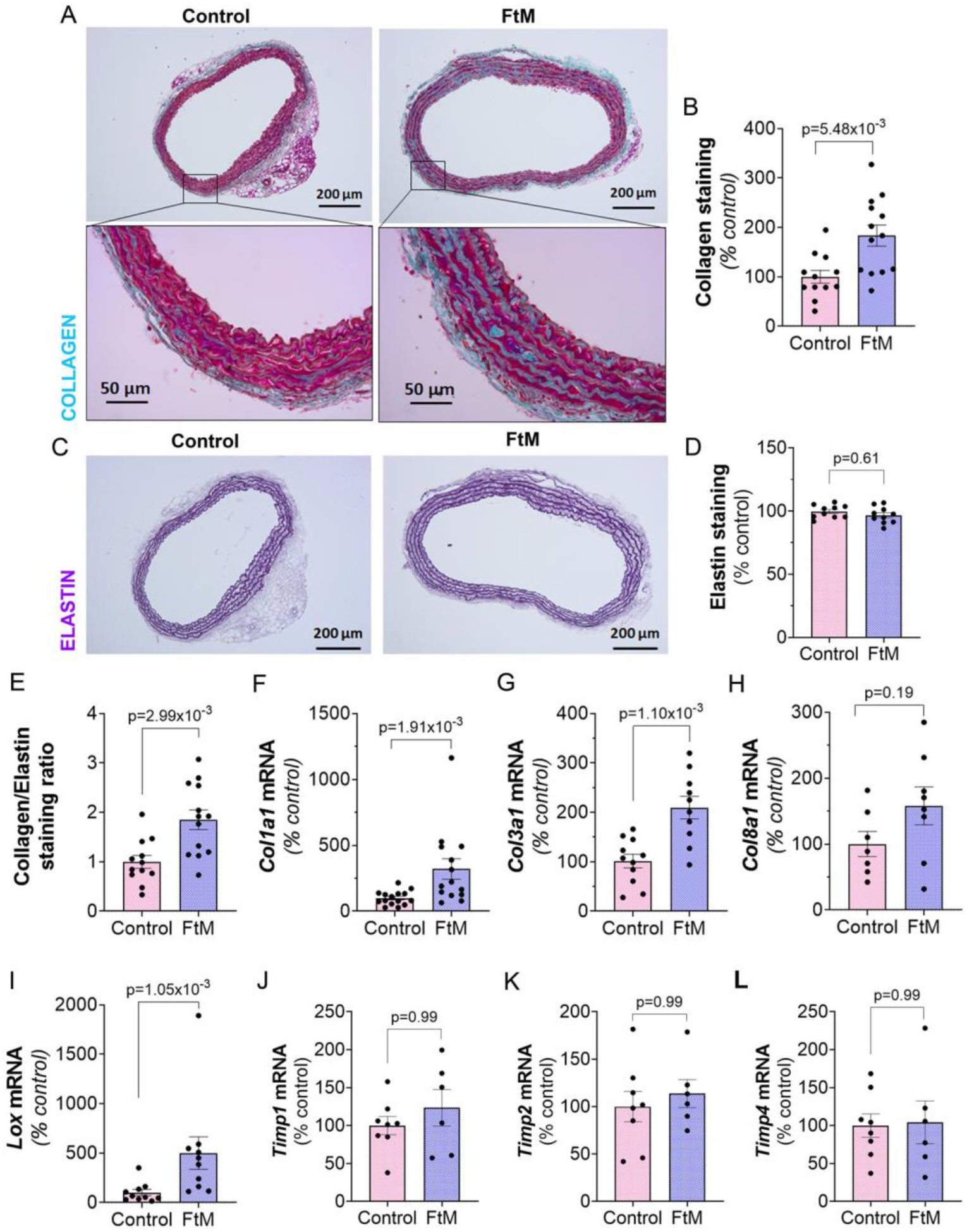
Perivascular fibrosis is also induced by mGAHT in FtM mice. (A) Aortic cross-sections were stained with Masson’s trichrome to assess collagen content. Upper panel scale bars: 200 µm, lower panel scale bars: 50 µm, (B) Collagen area was quantified from cross-sections using ImageJ software. (C) Aortic cross-sections were stained with Weigert’s elastin stain to assess elastin content. scale bars: 200 µm. (D) Elastin area was quantified from cross-sections using ImageJ software. (E) The collagen-to-elastin ratio was quantified using ImageJ software (n=12 and 13 mice/group). Gene expression associated with aortic wall fibrosis and extracellular matrice (Col1a1 (F) Col3a1 (G), Col8a1 (H), Lox (I), Timp1 (J), Timp2 (K), Timp4 (L) mRNA) were quantified by RT-qPCR in total heart extracts and normalized to 18S rRNA. (n=6 or 10 mice/group). Data were analyzed using the Mann-Whitney *U* test.

Again, similarly with the results we obtained in the heart, we found that the increased collagen content of the aortic wall was associated with increased *Col1a1*, *Col3a1* but not *Col8a1* mRNA levels in the aortas of FtM mice, in comparison to the one of female control mice (Figure 6F-H). Moreover, in addition to the increased expression of collagen chains, we found *Lox* mRNA was increased in the aorta of FtM mice, suggesting increased collagen cross linking which may also contribute to artery wall stiffness (Figure 6I). On the contrary to the heart, *Timp1*, *Timp2* or *Timp4* mRNA were not different in the aortas of FtM mice and female control mice (Figure 6J-L).

In conclusion, mGAHT in FtM mice increases collagen deposition and possibly cross-linking in the aortic wall, leading to a higher collagen-to-elastin ratio which may contribute to increased vascular stiffness.

### Testosterone induces a hybrid contractile–synthetic phenotype in SMCs

In contrast to the heart, medial collagen is not produced by fibroblasts but rather by smooth muscle cells undergoing a phenotypic transition from a contractile to a synthetic phenotype. We therefore tested whether testosterone would increase *Col1a1* and *Col3a1* mRNA expression in cultured SMCs. To do so, we used secondary cultured rat aortic SMCs transduced with AR encoding lentiviruses. Indeed, when cultured through few passages most cell culture lines loose expression of sex hormone receptors, notably ESR1 and AR. Consistent with our *in vivo* data; we found testosterone significantly increases *Col1a1* and *Col3a1* mRNA in SMCs (Figure S5A-B). Then we tested whether this was associated with a phenotypic switch of SMC characterized by increased expression of synthetic SMC markers and decreased expression of contractile SMC markers. As expected, testosterone significantly increased mRNA expression of several synthetic SMC markers including *Id2* and *Spp1* (Figure S5C-D). However, it did also increase mRNA expression of contractile SMC markers including *Acta2*, *Myh11* and *Tagln* (Figure S5E-G).

We verified whether the same results were observed *in vivo*. Consistent with our *in vitro* data, we found mGAHT induces both upregulation of the synthetic SMC markers *Id2* and *Spp1* and contractile SMC markers *Acta2*, *Myh11* and *Tagln* in the aorta (Figure 7A-E).

**Figure 7:**
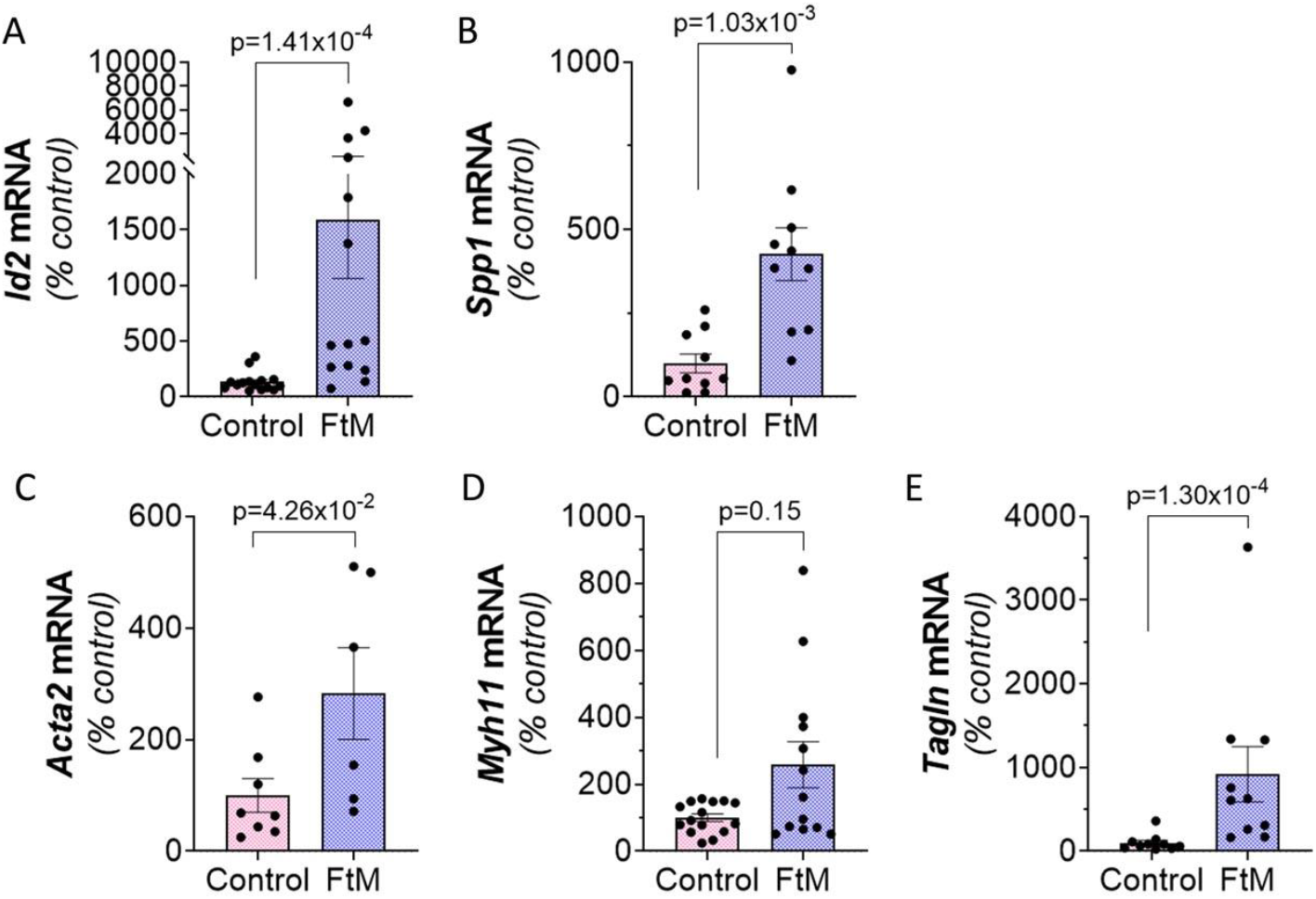
Phenotypic modifications of smooth muscle cells in the aortic wall of FtM mice following mGAHT. mGAHT is associated with increased expression of both synthetic and contractile SMC markers in the aortic wall of FtM mice. Inhibitor of DNA-binding 2 (Id2) mRNA (A) and Secreted Phosphoprotein 1 (Spp1) mRNA (B), two synthetic phenotype SMC markers, and Actin alpha 2 (Acta2) mRNA (C), Myosin Heavy Chain 11 (Myh11) mRNA (D), and Transgelin (Tagln) mRNA (E), three contractile phenotype SMC markers, were quantified by RT-qPCR in aortic extracts and normalized to 18S rRNA. (n=10mice/group). Data were analyzed using the Mann-Whitney U test.

Altogether these results demonstrate for the first time that testosterone promotes expression of *Col1a1* and *Col3a1* mRNA in SMCs displaying a hybrid contractile–synthetic phenotype.

### The effects of testosterone on SMCs are also associated with Slit3 overexpression

Finally, we tested whether, similar to the results we observed in cardiac fibroblasts, the aortic effects of mGAHT would be induced through *Slit3* overexpression. The expression of *Slit3* gene in the aortic wall is higher in FtM mice than in female control mice (Figure S6A). Beside we verified via RNA scope that *Slit3* mRNA was indeed detected in aortic SMCs (Figure S6B).

## DISCUSSION

The present study explored, for the first time, cellular and molecular mechanisms underlying the development of adverse cardiovascular events secondary to mGAHT in an original mouse model of FtM. More specifically, the present study demonstrates that mGAHT, especially supraphysiological levels of testosterone, induces overexpression of several genes encoding collagen chains notably COL1A1 in cardiac fibroblasts and aortic SMCs leading to cardiac fibrosis and arterial stiffness respectively. The mechanism by which testosterone promote *Col1a1* overexpression may involve SLIT3.

The pro-fibrotic effect of testosterone has been observed before, notably in studies that have investigated the cardiovascular impact of anabolic-androgenic steroid abuse. Indeed, autopsy-based studies have reported increased myocardial fibrosis in men with a history of anabolic-androgenic steroid use, including case reports documenting pathological myocardial remodelling with marked interstitial and perivascular fibrosis in weightlifters using anabolic-androgenic steroid ^27^. Consistently, preclinical studies in rats have shown that supraphysiological testosterone levels lead to increased cardiac mass, cardiomyocyte hypertrophy, and enhanced collagen deposition ^28,29^. Moreover, a duration-dependent effect of chronic high-dose testosterone on cardiac function was suggested in male rats, with concentric hypertrophy and increased ejection fraction observed after 4 weeks but attenuated after 12 weeks of treatment ^30^. In contrast to males, the fibrotic effect of supraphysiological testosterone in females is less documented. Recently, Brasil *et al.* demonstrated that administration of nandrolone decanoate in female rats induced marked cardiac hypertrophy, accompanied by increased interstitial collagen deposition and impaired contractile function, particularly at the highest doses ^31^.

No large, robust longitudinal studies clearly demonstrate left ventricular hypertrophy or increased myocardial mass in transgender men undergoing mGAHT. Recently, a prospective study using cardiac MRI reported a significant increase in myocardial mass in transgender men after 6 months of mGAHT, without associated impairment in cardiac function ^16^. While these findings suggest early structural remodelling, several methodological limitations must be noted (a small sample size, a short follow-up period, and, most importantly, no longitudinal data making it difficult to assess long-term clinical impact). Our findings demonstrate that testosterone induces cardiac fibrosis without overt cardiac dysfunction. This seemingly paradoxical dissociation may reflect a compensatory phase during which molecular adaptations preserve contractile function despite progressive fibrotic remodelling. Unlike the classical pattern observed in pathological cardiac hypertrophy, where a myosin heavy chain isoform switch from Myh6 to Myh7 (associated with slower and less efficient contraction) is typically expected, our data instead show a reduction in *Myh7* expression. This may result in an increased Myh6/Myh7 ratio, a molecular profile generally associated with enhanced contractile performance ^32^. Myh7 is also known to exhibit marked sex-dependent regulation. While sex has little influence on *Myh6* expression, *Myh7* is more highly expressed in the hearts of female than male mice ^33,34^. This elevated expression declines following ovariectomy, whereas orchidectomy does not alter *Myh7* expression in males, indicating that basal *Myh7* expression is differentially regulated between sexes. In this context, the reduction in *Myh7* expression observed following testosterone treatment in our study suggests that exogenous testosterone may specifically influence *Myh7* regulation in female mice.

However, testosterone does not always induce cardiac fibrosis. Indeed, recent studies have highlighted that physiological testosterone levels may exert protective effects on arterial compliance in men ^35^ whereas supraphysiological doses are associated with vascular dysfunction ^36^. Moreover, physiological doses of testosterone have been shown to reduce collagen production in cardiac fibroblasts from male rats ^37^. Additionally, when serum testosterone levels decreased in the setting of aging, testosterone replacement therapy alleviates cardiac fibrosis associated with aging ^38^.

Furthermore, to understand the inherent contribution of sex hormones and sex chromosome complement in cardiac fibrosis, Sakamuri *et al.* studied four core genotype mice comprising males with either XX or XY sex chromosome complement, castrated or not. Testosterone deficiency promotes arterial stiffening independently of sex chromosome complement but a significant collagen increase in castrated XX male mice (but no difference in XY male mice) is observed ^39^. Therefore, the mechanism, and context dependent pro- or anti-fibrotic effect of testosterone needs to be further investigated.

We found that testosterone-induced Col1a1 overexpression is associated with Slit3 overexpression. Interestingly, Slit3 is recently emerging as a critical regulator of cardiac fibrosis. Indeed, Slit3 was shown to be mainly produced by stromal cells producing fibrillar collagen (Col1a1 and Col3a1), including cardiac fibroblasts and vascular mural cells in the heart of both mice and human in the setting of cardiac pressure overload ^40^ ^25^. Most importantly, Slit3 deficiency was shown to abolish the fibrotic and hypertrophic remodelling induced by transverse aortic constriction or pulmonary artery banding in mice ^25^. Moreover, one study reported that Slit3 could be a transcriptional target of testosterone in the foetal rat gubernaculum ^26^ which is consistent with our study. Whether testosterone-induced Slit3 overexpression depends on the doses of testosterone or the karyotype of the cells remains to be further explored.

Unexpectedly, mGAHT did not induce cardiomyocyte hypertrophy in our study, despite the well-established relationship between androgens and cardiac size. Indeed, males generally exhibit larger hearts than females when adjusted for body weight, partly due to androgenic effects ^41^. Moreover, elevated serum testosterone levels were positively correlated with left ventricular hypertrophy in elderly women ^42^. This discrepancy may reflect the relatively short duration of testosterone exposure in our model, or suggest that fibrosis, rather than cardiomyocyte enlargement, is the predominant early response to supraphysiological testosterone in females.

In contrast to limited data documenting a possible effect of mGAHT on cardiac size, the relationship between testosterone levels and arterial stiffness is better established. First, increased vascular stiffness has been reported in conditions of moderate hyperandrogenism in women, particularly in polycystic ovary syndrome ^43^, and has also been replicated in transgender men, with substantially higher testosterone levels ^13^. Transmen treated with testosterone therapy have shown increased arterial stiffness in some studies, whereas transwomen receiving estrogen and anti-androgen therapy may exhibit decreased arterial stiffness ^35^. Intracarotid stiffness, assessed by pulse wave velocity, and aortic collagen content were found to be increased in an FtM mouse model treated with DHT compared with a control group ^14^. This increase in arterial stiffness occurred independently of changes in blood pressure, although the treatment duration was limited to 4 weeks. Santos *et al.* showed that mGAHT administered to FtM mice for 8 or 24 weeks resulted in increased blood pressure, particularly after the longer treatment period, highlighting the importance of treatment duration ^21^.

In conclusion, our findings demonstrate that mGAHT promotes cardiac and vascular fibrosis through distinct yet complementary mechanisms involving testosterone-induced *Col1a1* overexpression in cardiac fibroblasts and aortic smooth muscle cells, a process in which *Slit3* may play a central mediating role. These results provide a mechanistic basis for the increased cardiovascular risk observed in transgender men and open new avenues for research and therapeutic intervention.

## Acknoledgments

We thank Sylvain Grolleau, and Cedric Dupuy for their technical help.

